# Mu-rhythm-dependent rTMS of the motor cortex modulates thermal perception alongside corticospinal excitability

**DOI:** 10.64898/2026.12.19.775483

**Authors:** Chiara Leu, Melissa Null, André Mouraux, Giulia Liberati, Paolo Belardinelli

**Affiliations:** Institute of Translational Pain Medicine and TUM-Neuroimaging Center, School of Medicine and Health, Technical University of Munich, Munich, Germany; Center for Brain and Mind (CIMeC), University of Trento, Rovereto, Italy; Institute of Neuroscience, Université catholique de Louvain, Brussels, Belgium; Psychological Sciences Research Institute, Université catholique de Louvain, Louvain-la-Neuve, Belgium

**Keywords:** rTMS, excitability, brain-state-dependent stimulation, mu-rhythm, pain, nociception

## Abstract

Brain-state-dependent real-time repetitive transcranial magnetic stimulation (rTMS), delivered during the sensorimotor mu-rhythm troughs, can induce stronger long-term potentiation (LTP)-like increases in corticospinal excitability than conventional stimulation. Whether delivering rTMS at a specific phase of the sensorimotor mu-rhythm also influences its effects on pain perception and nociceptive processing remains unclear

In this proof-of-concept study, eleven healthy participants completed two sessions: a trough-triggered (plasticity) condition, in which 100 Hz rTMS triplets were delivered upon real-time detection of mu-rhythm troughs in a Hjorth-C3 montage, and a control condition, in which the same number of triplets was delivered at random phases.

Corticospinal excitability was assessed using single-pulse TMS and hand electromyography (EMG). Contact-heat evoked potentials (CHEPs) elicited by brief heat pain stimuli applied to the right forearm were recorded using electroencephalography (EEG), alongside ratings of stimulus intensity and painfulness. Measurements were obtained before and immediately, 20, and 40 minutes after rTMS stimulation.

Motor evoked potentials (MEPs) increased following brain-state dependent stimulation, with the strongest effects at 40 minutes post-intervention. Perceived stimulus intensity also showed a modest increase at this timepoint, with no comparable changes in the control condition. No effects were detected on CHEP amplitudes or binary painfulness classifications.

Despite the small sample size and limited effect magnitude, these findings demonstrate the feasibility of this approach and provide preliminary evidence that brain-state dependent modulation of cortical excitability may influence sensory aspects of pain perception. Larger studies are warranted to confirm these effects and explore their potential for individualized pain modulation.

**Highlights:**

- Proof-of-concept for mu-rhythm dependent rTMS feasibility in pain research.
- Trough-triggered stimulation increased corticospinal excitability.
- Heat pain intensity perception increased modestly after rTMS.
- First evidence of perceptual modulation after state-dependent rTMS.

## 1. Introduction

Despite well-documented neuromodulatory effects across sensory, motor, and cognitive domains of repetitive transcranial magnetic stimulation (rTMS), its efficacy remains limited by substantial inter-individual variability [1], much of which has been attributed to differences in ongoing brain activity at the time of stimulation [2]. Brain-state-dependent stimulation paradigms address this by using real-time neural signals (e.g., EEG-derived oscillatory activity) to trigger rTMS pulses contingent on the cortex’s current “state” [3, 4], enabling more precise, individualized modulation tailored to a given brain’s moment-to-moment dynamics. A state-of-the-art demonstration of this principle showed that high-frequency rTMS pulses delivered at the trough phase (i.e. negative peak) of the sensorimotor mu-rhythm can selectively enhance corticospinal excitability [5]. The generalizability of this concept has since been demonstrated across stimulation frequencies and cortical targets, including low-frequency motor cortex (M1) stimulation [6] and theta phase-dependent stimulation of the prefrontal cortex [7]. Whether such brain-state-dependent modulation also translates into changes in sensory perception, however, remains largely unexplored.

Such targeted modulation of cortical excitability has broad translational implications, particularly in pain processing. Cortical networks involved in pain processing exhibit bidirectional interactions with excitability: experimentally altering cortical excitability can modulate the perception of nociceptive stimuli, an effect that is thought to involve distributed sensorimotor and fronto-limbic networks implicated in pain processing and evaluation [8, 9]. In the case of M1 stimulation, these effects are thought to involve interactions with distributed cortical and subcortical pain modulatory networks, including thalamic and brainstem pathways [9-11]. Conversely, persistent pain is associated with maladaptive plasticity and disruptions of cortical inhibitory-excitatory balance, reflected in abnormal cortical excitability and altered network function in chronic pain conditions [12-14]. Brain-state-dependent rTMS offers a mechanistically informed tool to probe this link, enabling precise, individualized modulation of excitability and a test of how such modulation influences downstream cortical responses and pain perception. Here, we ask whether excitability enhancement induced by a high-frequency, a mu-rhythm phase-dependent rTMS protocol can modulate contact-heat evoked potentials (CHEPs) and the perception of brief heat pain stimuli; a step toward linking brain-state-dependent stimulation with functional sensory outcomes relevant to chronic pain.

In this proof-of-concept experiment, we thus sought to increase corticospinal excitability using a brain-state-dependent rTMS protocol targeting the trough of the sensorimotor mu-rhythm repetitively with high-frequency (100 Hz) rTMS pulses [5] and to determine whether resulting changes in excitability translate into changes in perception of heat stimuli and nociceptive processing in healthy participants. Perceived stimulus intensity was rated on a numerical rating scale (NRS) while pain perception was assessed separately using a binary yes/no response. Neural responses to the heat stimuli were quantified by recording CHEPs using surface electroencephalography (EEG). Baseline measures were obtained prior to stimulation, and outcomes were reassessed at three post-stimulation time points (t0, t20, t40) following the rTMS intervention to track potential plasticity-related effects. To account for nonspecific stimulation effects, a separate control session was conducted in which the same rTMS pulses were delivered with a randomized timing with respect to the ongoing mu-rhythm.

## 2. Methods

### 2.1. Participants

Healthy right-handed volunteers aged 18-35 years were recruited via social media and university mailing lists and compensated with €12/h. Participation involved a 2-hour screening session and two approximately 3-h long experimental sessions in randomized condition order. 11 participants completed all sessions (6 female, 28 ± 4 years old).

As this project was undertaken within the constraints of a small collaborative grant between the University of Trento and UCLouvain, further participant recruitment was not feasible. The study was therefore designed as a proof-of-concept investigation of feasibility and preliminary effects rather than adequately powered confirmatory hypothesis testing.

Exclusion criteria included having any metal implants, pacemakers or other implanted devices in or around the brain, pregnancy, epilepsy, serious neurological or psychiatric disorders, regular use of psychotropic medication, intake of paracetamol or nonsteroidal anti-inflammatory drugs within 12 hours before the experiment, and recent trauma or skin disease affecting upper limbs. All participants provided written informed consent prior to the beginning of the assessment and were informed that they could withdraw from the experiment at any given time without repercussions. All procedures conformed to current TMS safety guidelines [15] and were approved by the local research Ethics Committee (University of Trento, prot. Nr. 2021-035).

Experiment-specific exclusion criteria included a resting motor threshold (RMT) ≥ 60% of the maximal stimulator output, due to potential coil overheating during rTMS, and a visually identifiable alpha band (8-13 Hz) peak in the resting-state power spectrum.

### 2.2. Thermonociceptive stimulation

A thermal cutaneous stimulator (TCS II with T03 probe, QST.Lab, Strasbourg, France) was used to deliver brief thermonociceptive stimuli on the right volar forearm of the participants. The probe was set with 15 micro-Peltier elements (each ∼7.7 mm2, arranged in a 30-mm diameter circle), whose temperature can vary at rates of 300 °C/sec. We used stimulation parameters that elicit neural responses comparable to laser-evoked potentials [16]. To achieve this, the temperature increased from 35°C at baseline to 62°C, holding this temperature a duration of 200 ms. For each timepoint, 40 such heat stimuli were delivered to the right volar forearm of the participant, varying the position after each applied stimulus.

### 2.3. Behavioral measures

After each heat stimulus, participants were asked to evaluate their perception of the stimulation on an intensity scale from 0 (“no perception”) to 10 (“most intense perception imaginable”) as well as whether they perceived the stimulation as painful (“yes” / “no”). Participants were instructed to give spontaneous answers, reflecting their perception as adequately as possible. A painful stimulation was described as burning, pricking or stinging sensation.

### 2.4. EEG and EMG recording

EEG signals were recorded using an elastic electrode-cap with 64-channel TMS compatible Ag/AgCl sintered ring electrode cap (EasyCap GmbH, Germany), electrodes arranged according to the international 10-20 system. Signals were digitalized at 5000 Hz and stored for offline analyses (NeurOne Tesla, Bittium Biosignals Ltd., Finland). To maintain a clear signal, the direct-current offset was limited to 5 kΩ. Online reference electrode was FPz, while Oz was used as ground electrode.

Electromyography (EMG) electrodes were placed on the abductor pollicis brevis (APB) and first dorsal interosseous (FDI) muscle of the relaxed right hand in a belly-tendon montage (5000 Hz sampling rate, 0.16 Hz - 1.25 kHz bandpass filter) to measure motor evoked potentials (MEPs) elicited by the TMS.

### 2.5. Transcranial magnetic stimulation

A MagPro XP Stimulator (MagVenture A/S, Denmark) connected to a figure-of-eight coil (CB60) was used to deliver biphasic 300-μs pulses to the left M1 (right hand representation). The motor hotspot for the APB or FDI muscle was identified by moving the coil over the motor cortex to locate the site producing maximal and consistent MEPs, with coil orientation maintained at approximately 45° to the sagittal midline. The identified hotspot was marked in the SofTaxic Neuronavigation System (E.M.S., Italy), to ensure consistent targeting throughout each session and was re-identified at the beginning of each session.

RMT was defined as the stimulation intensity eliciting MEPs > 100 µV in at least 10 of 20 trials in either the FDI or APB. Single-pulse TMS was delivered at 110% RMT, and rTMS pulses at 80% RMT. The RMT determined during screening was used in both experimental sessions.

#### 2.5.1. Real-time mu-phase-dependent high frequency stimulation

Real-time signal processing was carried out by the BOSS device (Sync2Brain, Germany), running as a Simulink real-time model [5] in MATLAB (Mathworks Ltd, USA, R2017b).

To extract local sensorimotor mu oscillations with minimal contamination from neighboring sources, an orthogonal Hjorth-style Laplacian derivation was computed by subtracting the weighted average of the four nearest neighbors (FC1, FC5, CP1, CP5; weight = 0.25 each) from C3, yielding the C3-Hjorth signal. This signal was continuously processed in 500-ms sliding windows at 500 Hz. Instantaneous phase was estimated using an autoregressive forward prediction approach: the Hjorth-C3 signal was bandpass filtered (8–13 Hz), trimmed to reduce edge artifacts, and used to fit a Yule-Walker autoregressive model. The model extrapolated the signal 128 ms into the future, allowing phase estimation at the current time point via Hilbert transform. In parallel, spectral power in the mu band was derived from the same sliding window using a higher-order autoregressive model. TMS was triggered only when the target phase and a predefined power threshold were detected simultaneously, ensuring phase- and state-specific delivery of TMS pulses (see Zrenner, Desideri [5]). The stimulation was applied in triplets at 100 Hz, for a total of 200 triplet-pulses administered at 80% RMT.

### 2.6. Experimental procedures

#### 2.6.1. Screening session

Participants completed TMS standardized safety and eligibility questionnaires, in accordance with established guidelines [15]. EEG electrodes were placed at FC1, FC5, CP1, CP5, and C3 to form a C3-centered Hjorth-montage, and EMG electrodes were attached to the right APB and FDI. A 5-min resting-state EEG (rsEEG) was recorded, after which the left M1 hotspot was localized and the individual RMT determined. To evaluate the effect of heat stimulation on MEP amplitude, participants received 50 single-pulse TMS stimuli at 110% RMT over the motor hotspot (*pre-pain*), followed by 40 heat stimuli applied to the right volar forearm, and a second set of 50 TMS stimuli at 110% RMT (*post-pain*).

#### 2.6.2. Experimental sessions

At the beginning of each session, participants completed a brief state questionnaire, including sleep quality and recent alcohol consumption. A 64-channel EEG cap was mounted, followed by 5-min rsEEG recording during which participants kept their gaze on a fixation cross. The Hjorth-C3 alpha peak was extracted from the rsEEG to determine the mu-rhythm frequency target (see 2.7.3), and the right APB or FDI motor hotspot was identified as described above. Baseline measurements consisted of 40 brief heat stimuli followed by 50 single-pulse TMS stimuli. Subsequently, participants received 200 high-frequency rTMS triplets at 80% RMT, delivered at either the trough of the mu-alpha rhythm (phase-aligned condition) or a random phase (control condition) (Figure 1). Participants and experimenter were blinded to the condition. Heat pain and TMS measurements were repeated immediately (*t0*), 20 minutes (*t20*) and 40 minutes (*t40*) after rTMS stimulation followed by a 5-min rsEEG.

**Figure 1.**
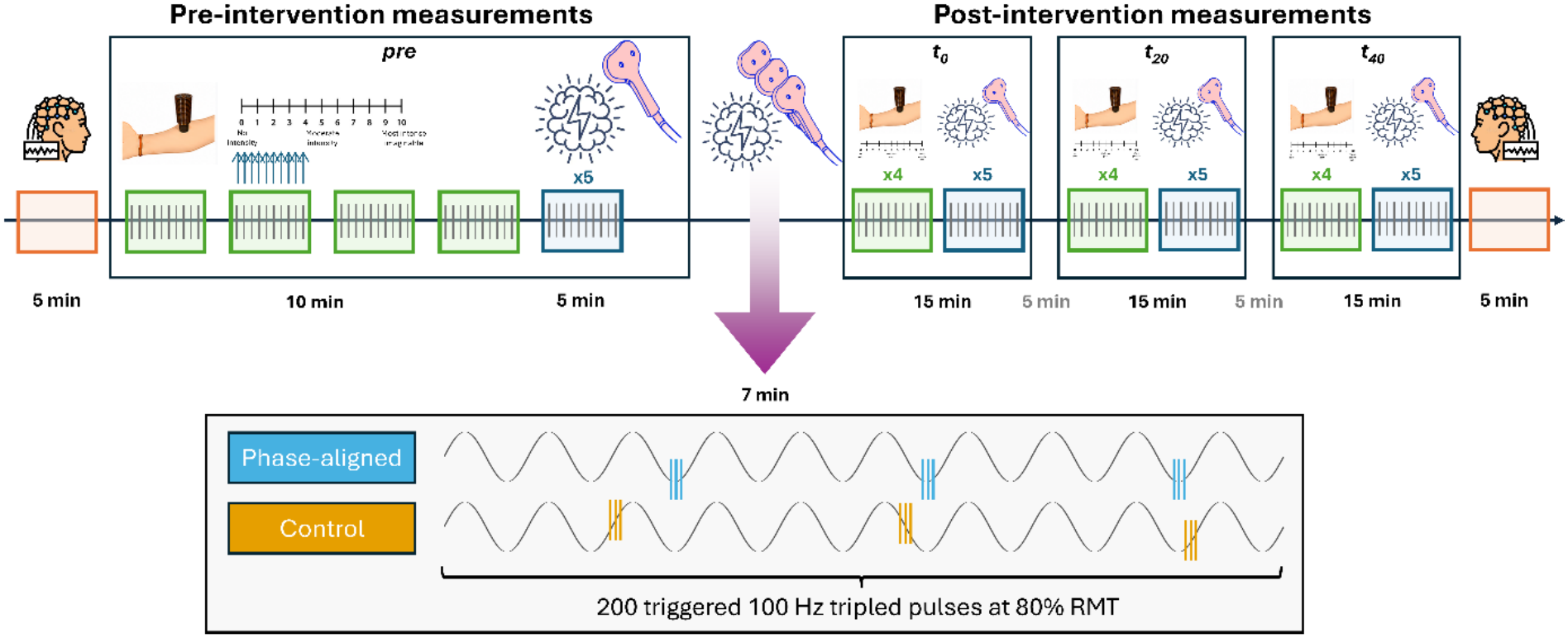
Experimental protocol. Perceived stimulus intensity was assessed using numerical rating scale (NRS; 0 = “no perception” and 10 = “most intense perception imaginable”), while pain perception was assessed separately using a binary yes/no response. Cortical responses to noxious heat stimuli were recorded as contact-heat evoked potentials (CHEPs) using EEG, alongside measures of corticospinal excitability obtained with single-pulse TMS. A brain-state–dependent high-frequency rTMS protocol was then applied, targeting the trough of the sensorimotor mu-rhythm to enhance corticospinal excitability. In a matched control session (≥3 days apart from the phase-aligned session), the same 200 triplet pulses were delivered in a randomized order. Measurements were obtained at baseline and at three post-stimulation time points (t0, t20, t40; immediately after, 20 min after, and 40 min after rTMS) to track stimulation-induced changes over time. At the beginning and end of each experimental session, a 5 min resting-state EEG (eyes open) was recorded.

### 2.7. Preprocessing

The EEG and EMG recordings were preprocessed using the Letswave7 (www.letswave.org) and FieldTrip [17] toolbox running on MATLAB (2022a The MathWorks). The data were downsampled to 1000 Hz to reduce their size and preprocessing time.

#### 2.7.1. CHEPs preprocessing

EEG data were bandpass filtered (4^th^ order Butterworth, 0.5 to 30 Hz), and unused channels (ABP, FDI, Oz, Fpz) were removed. Data were average-referenced and segmented into 1.5s epochs (-0.5s before to 1s relative to stimulation). Ocular artifacts were removed using an Independent Component Analysis (Fast ICA algorithm using 62 components) [18]. Noisy channels were interpolated from their 3 neighboring electrodes. Data were then re-referenced to the average and baseline-corrected by subtracting the 0.5 s preceding stimulation. N2-P2 amplitudes were determined in a 300-550 ms timeframe after the heat pulse as the maximal negative (N2) and positive (P2) deflections. Finally, all trials were averaged within participant, condition and timepoint.

#### 2.7.2. EMG preprocessing

A 3^rd^ order Butterworth bandpass filter ranging from 20 to 100 Hz was applied, followed by a notch filter between 49 and 51 Hz to remove remaining line noise. The data were then segmented relative to the delivered TMS pulse, to a duration of 1.5s (-0.5s vs to 1s, relative to the TMS pulse). Peak-to-peak amplitudes of the MEPs were detected within a 20-40 ms time window after the TMS pulse. The remaining trials were then averaged separately for the FDI and APB channel. The channel with the larger activity was subsequently chosen for the analysis. Finally, all trials were averaged per participant, condition and timepoint.

#### 2.7.3. Resting-state EEG

To individualize the brain-state-dependent stimulation protocol, each participant’s peak mu-alpha-rhythm frequency (PAF) was estimated from the C3-Hjorth signal recorded during each session’s rsEEG. Preprocessing comprised average re-referencing, band-pass filtering (1-100 Hz), line-noise removal (48–52 Hz band-stop, 3rd order), demeaning, and segmentation into 5-s epochs. The C3-Hjorth signal was resampled to 1000 Hz, and fractal (aperiodic) and oscillatory components were separated using IRASA [19] (1-45 Hz, 0.2-Hz resolution). PAF and PAF power were defined as the frequency and power of the maximum oscillatory peak between 8–12 Hz respectively. The same pipeline was applied to pre- and post-session rsEEG from the phase-aligned and control conditions. PAF, PAF power, and aperiodic exponent were extracted.

The aperiodic exponent was estimated as the negative slope of a linear regression fitted to the fractal spectrum in log-log space from 2-40 Hz, excluding bins with non-positive power.

### 2.8. Statistical analysis

Statistical analyses were carried out in R (version 4.6.1; R Core Team, 2026), using the *BayesFactor* [20] and *brms* package [21]. Primary outcomes were MEPs, CHEPs, perceived stimulus intensity, and pain perception; exploratory outcomes included CHEP N2 and P2 latencies and rsEEG-derived aperiodic exponent, PAF, and PAF power.

Bayesian linear mixed-effects models were fitted separately for each primary outcome as well as CHEP latencies and amplitudes using the formula *outcome* ∼ *condition × timepoint + (1* | *subject)*. The same model was applied to assess rsEEG-derived aperiodic exponent, PAF, and PAF power, but with pre- and post-session measurements as the two timepoints. Models were estimated using Markov chain Monte Carlo sampling with default priors provided by *brms*. Posterior estimates are reported with 95% highest posterior density (HPD) intervals. Planned posterior contrasts were used to estimate between-condition differences at each timepoint and within-condition changes from pre-rTMS to each subsequent timepoint.

A Bayesian paired-samples t-test was used to assess whether post-pain MEP amplitudes differed from pre-pain amplitudes recorded during the screening session.

## 3. Results

Complete posterior summaries of all model parameters and planned contrasts are provided in the Supplementary Materials for both primary (Tables S.1-1.2) and exploratory analyses (CHEPs components Tables S.2-2.2, rsEEG markers: Tables S.3-3.2).

### 3.1. Screening

The recorded PAF was 10.98 ± 1.03 Hz (mean ± SD, range: 8.42-11.96Hz), identified from the power spectrum of the rsEEG recorded at the beginning of the screening session. Comparable MEP amplitudes were recorded before and after heat pain stimulation (mean ± SD: *pre* = 174.25 ± 130.67, *post* = 168.44 ± 128.67). A Bayesian paired-samples t-test provided moderate evidence for the absence of a pre-post difference in MEP amplitude (BF_01_ = 3.19).

### 3.2. Phase target of mu-rhythm dependent rTMS pulses

We further evaluated the accuracy of rTMS timing relative to the ongoing mu-rhythm. For each triplet pulse, the instantaneous phase of the sensorimotor mu-rhythm was estimated at the time of stimulation using the C3-Hjorth montage (Figure 2). As intended, the control condition showed a random distribution of stimulation phases. In contrast, the phase-aligned (i.e. negative peak /trough) condition consistently targeted the negative phase of the oscillatory cycle (183.20° ± 65.51°).

**Figure 2:**
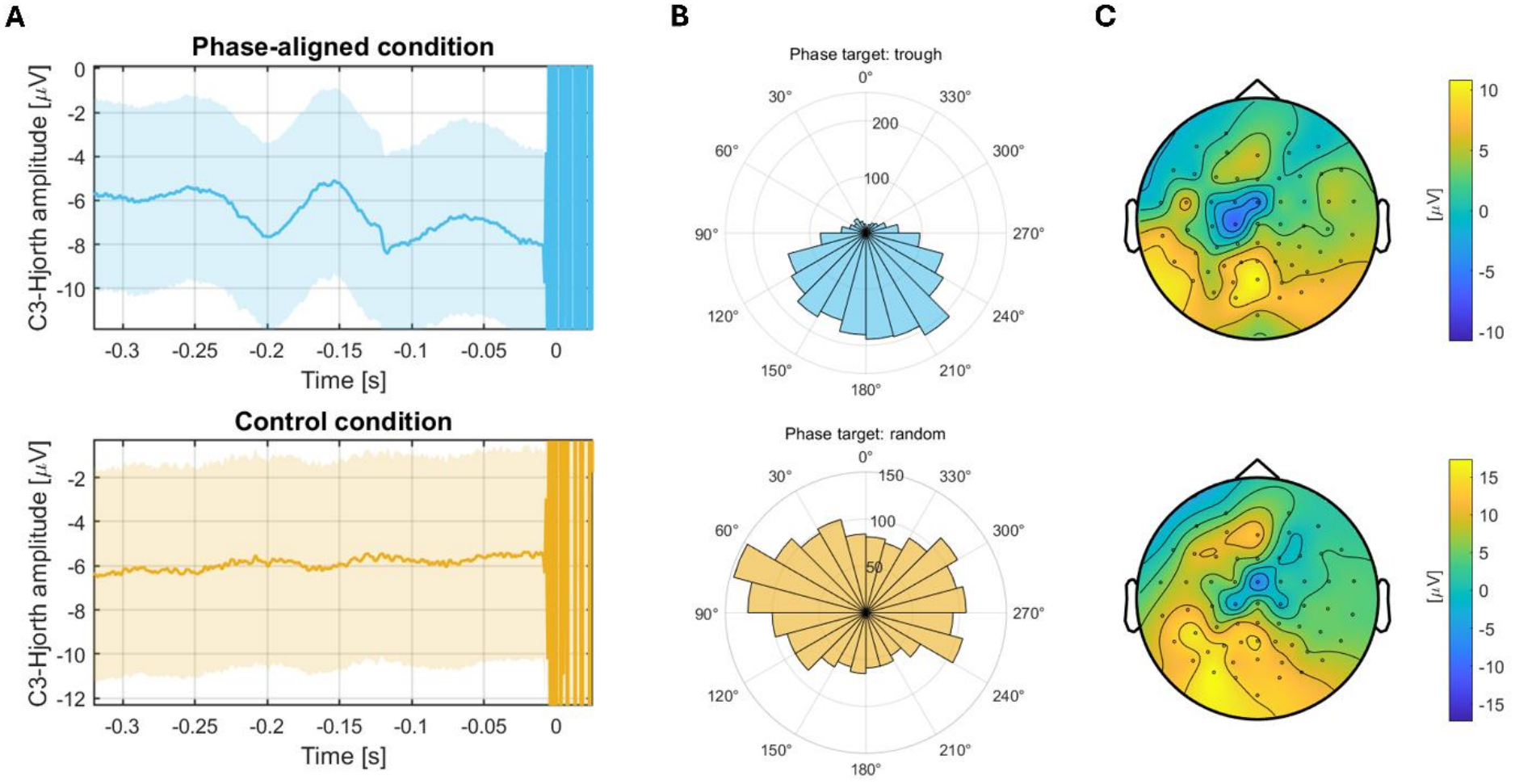
EEG activity and phase distributions relative to the rTMS trigger for the two experimental conditions. The top row shows the phase-aligned condition, while the bottom row shows the control condition. (A) EEG traces during the 300 ms preceding the rTMS artifact, illustrating the pre-stimulation waveform. (B) Rose plots showing the distribution of instantaneous EEG phases at the moment of the rTMS trigger. (C) Scalp topographies depicting the spatial distribution of EEG activity at the same timepoint.

### 3.3. Primary analyses

#### 3.3.1. Motor-evoked potentials

MEP amplitudes at baseline were comparable between conditions. Following the intervention, MEP amplitudes increased in the phase-aligned condition, whereas they remained largely unchanged in the control condition. This resulted in a clear between-condition difference at the 40-minute post-stimulation assessment, as reflected by both the posterior contrasts, with the corresponding credible interval excluding zero (Figure 3 A-C).

**Figure 3:**
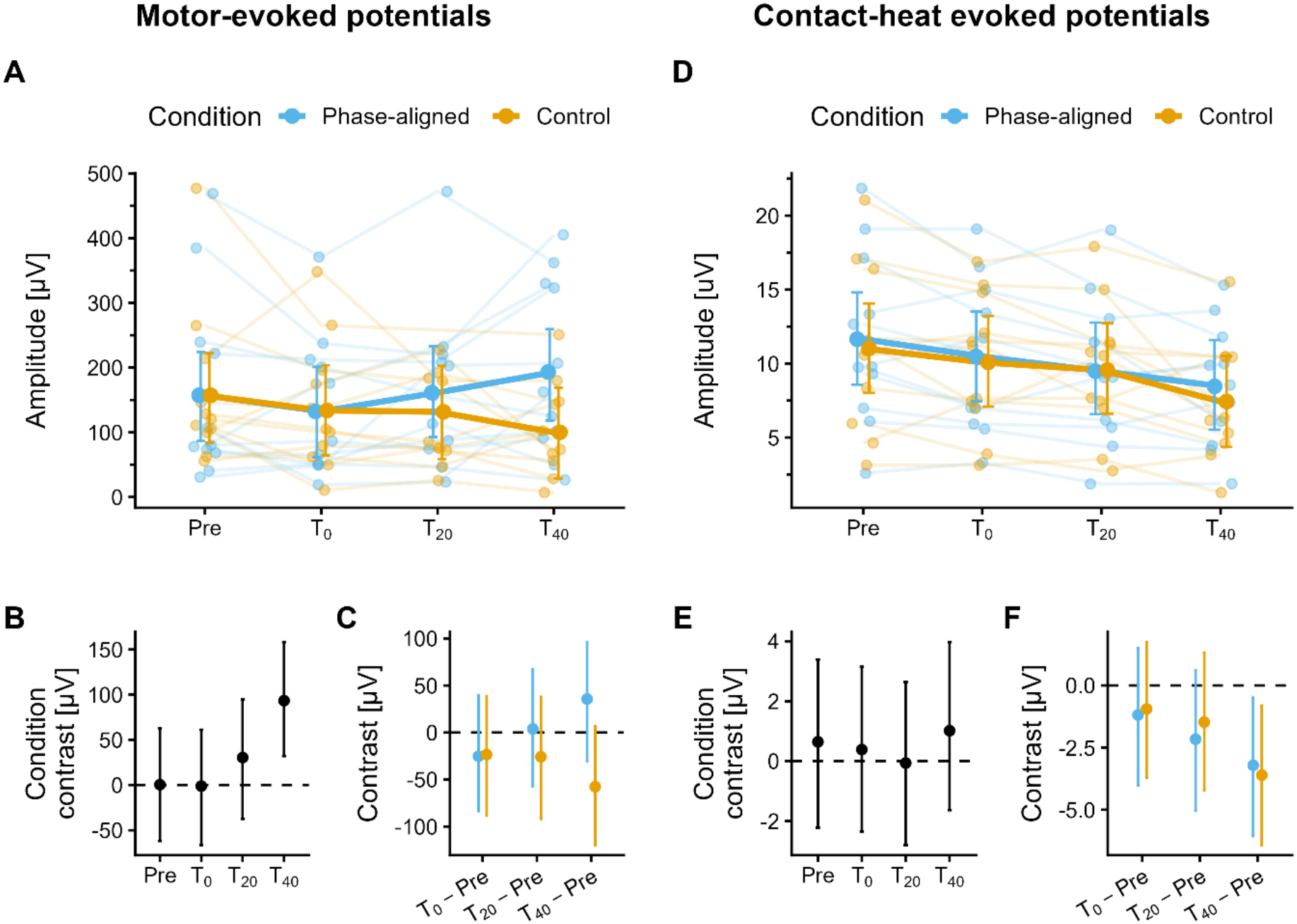
Effects of brain-state-dependent stimulation on neurophysiological outcomes. Top panels show individual participant data and within-subject trajectories overlaid with posterior estimated marginal means and 95% highest posterior density (HPD) intervals for each stimulation condition. The bottom left panels show posterior pairwise contrasts between conditions (Phase-aligned – Control) at each timepoint, while bottom right panels show posterior contrasts across timepoints (t_x_ – Pre) within each condition. Error bars indicate the 95% HPD intervals, dashed lines indicate zero difference. (A-C) Motor-evoked potential (MEP) amplitudes. (D-F) Contact-heat evoked potential (CHEP) amplitudes.

#### 3.3.2. Contact-heat evoked potentials

CHEP peak-to-peak amplitudes decreased over time, with posterior contrasts indicating a reduction from pre-stimulation to 40 minutes post-stimulation in both the phase-aligned and control condition. However, this temporal decrease did not differ between conditions, and no between-condition differences were observed at any timepoint (Figure 3 D-F).

#### 3.3.3. Perception of heat stimuli

Relative to baseline, perceived stimulus intensity remained stable in the control condition but showed a modest increase in the phase-aligned condition 40 minutes after stimulation, with a positive between-condition difference at this timepoint (Figure 4 A-C). Yet, this effect did not extend to the binary classification of painful stimuli. Across conditions and time points, the number of stimuli judged as painful remained virtually unchanged (Figure 4 D-F), indicating a dissociation between changes in perceived intensity and categorical pain judgments.

**Figure 4.**
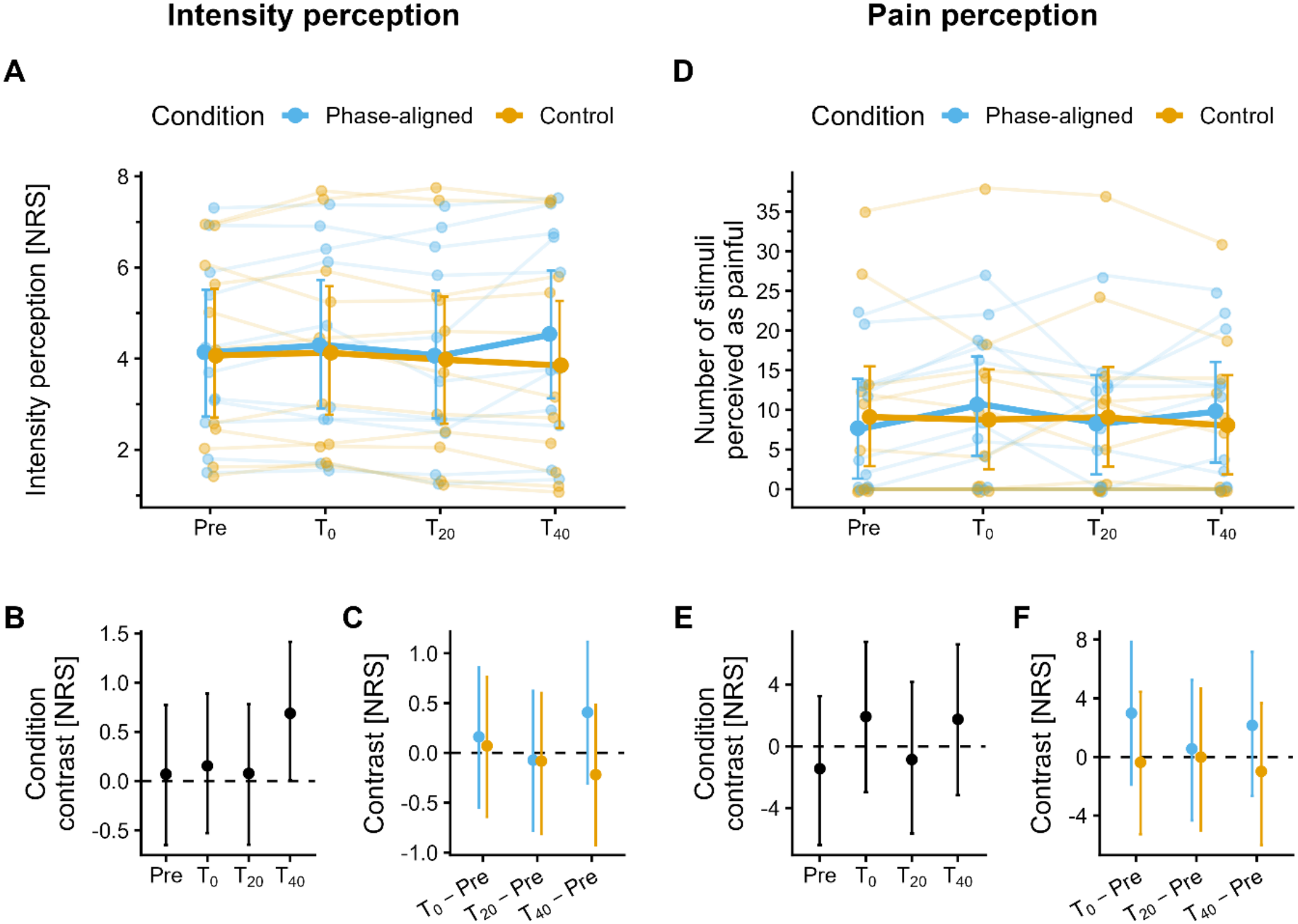
Effects of brain-state-dependent stimulation on perception of thermonociceptive stimuli. Top panels show individual participant data and within-subject trajectories overlaid with posterior estimated marginal means and 95% highest posterior density (HPD) intervals for each stimulation condition. The bottom left panels show posterior pairwise contrasts between conditions (Phase-aligned – Control) at each timepoint, while bottom right panels show posterior contrasts across timepoints (t_x_ – Pre) within each condition. Error bars indicate the 95% HPD intervals, dashed lines indicate zero difference. (A-C) Intensity perception (numerical rating scale (NRS) from 0 = no perception to 10 = most intense perception imaginable. (D-F) Pain perception (binary indication: yes/no).

### 3.4. Exploratory analyses

N2 and P2 latencies were largely stable across timepoints. At T20, both measures showed a tendency towards longer latencies in the phase-aligned compared with the control condition, with clearer evidence for a between-condition difference for P2 latency. No clear condition differences were observed at the other timepoints. N2 and P2 amplitudes decreased over time. From baseline to 40 minutes after rTMS, the reduction was clearest for N2 in the phase-aligned condition and for P2 in the control condition. Both components showed changes in the same direction in the other condition, with no clear evidence of an overall condition effect or a condition-by-time interaction (Tables S.2–S.2.2).

Exploratory resting-state EEG analyses investigated the aperiodic exponent as a potential marker of rTMS-related changes in cortical activity, given its association with corticospinal excitability [22] and its proposed relationship with cortical excitation/inhibition balance [23]. PAF power increased from pre- to post-session in the phase-aligned condition, but no clear between-condition differences were observed; no clear effects were found for the aperiodic exponent or PAF (Tables S.3-S.3.2).

## 4. Discussion

The present study provides evidence that high-frequency rTMS theta burst-like triplets at 100 Hz delivered at the trough of the individual sensorimotor mu rhythm increased corticospinal excitability relative to the control condition, with effects emerging most prominently 40 minutes after stimulation. In addition, perceived heat stimulus intensity showed a corresponding, albeit more uncertain, tendency towards modulation, providing preliminary evidence that brain-state-dependent stimulation may influence perception alongside corticospinal excitability - an observation that, to our knowledge, has not previously been reported. In contrast, no stimulation-related changes were observed in contact-heat-evoked potentials beyond habituation effects common to both conditions, and the proportion of stimuli classified as painful remained similar across conditions.

The observed MEP changes suggest that brain-state-dependent stimulation targeting the trough of the mu-rhythm, measured online using a C3-Hjorth montage, was delivered with sufficient temporal precision to induce changes in corticospinal excitability. However, effects were smaller and emerged later than anticipated based on prior literature [5]. Despite the overall similarity of the study designs, several factors may explain the discrepancy. The stricter mu-alpha power-based inclusion criteria in the previous study may have resulted in a more selective sample, while repeated heat pain stimuli applied immediately before MEP assessment might have attenuated corticospinal excitability in the present study. Although the screening revealed no consistent effect of the heat stimulation on MEP amplitude, repeated pain exposure may still have modulated corticospinal excitability within the experimental protocol, as experimental pain has been shown to reduce MEPs [24]. Thus, the observed effects may underestimate the intervention-related changes. In addition, substantial inter-individual variability in responsiveness to non-invasive stimulation paradigms might have further obscured group-level effects. Recent work on mu-rhythm-guided rTMS reported a pronounced responder to non-responder split, with only about half of participants showing the expected changes in corticospinal excitability [25]. Such variability is particularly relevant in the present small sample, even when stimulation timing relative to the ongoing oscillatory phase is accurate.

Previous studies have shown that excitatory M1-rTMS can modulate experimental pain in healthy individuals, although effects vary across stimulation protocols and outcome measures [26-30]. Whereas conventional high-frequency M1-rTMS is most commonly associated with analgesic effects, our μ-rhythm phase-dependent intervention slightly increased perceived stimulus intensity, which emerged alongside enhanced corticospinal excitability. This discrepancy may reflect fundamental differences between conventional open-loop stimulation and stimulation synchronized to a specific phase of the ongoing sensorimotor mu-rhythm, which is thought to reflect cyclical fluctuations in excitability within a distributed thalamo-cortical sensorimotor network [31, 32]. Consistent with this state-dependent framework, somatosensory perception has been demonstrated to vary across the mu-alpha band oscillatory cycle, suggesting that perceptual sensitivity fluctuates with ongoing brain state [33]. Stimulation during high-excitability phases could therefore engage a larger population of responsive neurons and amplify network-level effects. Thus, mu-rhythm-guided rTMS may bias the responsiveness of a broader sensorimotor network that overlaps with key nodes of nociceptive processing and modulation, including S1, thalamic relay nuclei, prefrontal cortex, and brainstem structures [34-36].

M1 stimulation might influence nociceptive processing through multiple, potentially distinct mechanisms, including modulation of sensorimotor circuits involved in processing ascending nociceptive input [37], and engagement of cortical and subcortical pathways involved in descending pain modulation [8, 10, 11, 38]. In this context, mu-rhythm-guided stimulation could influence the responsiveness of sensorimotor circuits to incoming sensory information, given the association of mu-rhythm activity with sensorimotor cortical excitability and corticospinal output [39, 40]. However, its relationship with descending pain modulation remains unclear. The present findings cannot establish whether the observed perceptual changes reflect altered nociceptive processing, descending modulation, or higher-order sensory and attentional processes.

In contrast to the observed modulation of perceived intensity, no corresponding effect was found for the categorical classification of stimuli as painful. This dissociation may reflect differences in the decision processes underlying continuous intensity ratings and binary pain classifications. Whereas intensity ratings provide a graded estimate of perceived stimulus magnitude [41], classifying a stimulus as painful requires a categorical decision based on both sensory evidence and an internal decision criterion [42]. Consequently, pain classifications are more susceptible to influences such as prior experience, expectations, attention, and contextual factors, which can increase response variability and reduce sensitivity to subtle changes in sensory processing [43, 44]. As a result, modest changes in the underlying sensory representation, such as those reflected in intensity ratings, may not be sufficient to consistently shift the decision boundary required for a stimulus to be labelled as painful. This pattern might reflect an influence of mu-rhythm dependent stimulation on the processing of thermonociceptive input within sensorimotor networks, with downstream effects that were sufficient to influence continuous perceptual judgments but not categorical pain decisions.

To determine whether the observed changes in perceived intensity were reflected in markers of nociceptive processing, we examined cortical responses to the applied heat stimuli. CHEP amplitudes progressively decreased across timepoints, which might reflect habituation to the repeated heat stimuli, as previously observed following repetitive heat stimulation with variable interstimulus intervals [45]. Repeated exposure may also have reduced the salience of the stimuli, which can influence nociceptive evoked responses [46]. Although N2 and P2 latencies can provide complementary information on the timing and efficiency of cortical processing beyond response amplitudes, exploratory analyses revealed only small differences, most apparent around 20 minutes post-stimulation. Given their exploratory nature and the lack of a consistent pattern across timepoints, these findings should be interpreted cautiously. Similar dissociations between cortical nociceptive evoked responses and subjective pain-related measures have been reported in the recent rTMS literature. For example, Li, Liu [28] demonstrated that high-frequency rTMS over M1 can modulate components of nociceptive evoked potentials, including P2 amplitude, while not producing consistent changes in pain perception. This pattern further supports the notion that changes in evoked neurophysiological responses do not necessarily translate into corresponding changes in subjective experience. In line with this thought, rTMS-induced effects on pain processing may be differentially expressed across levels of the system, with evoked cortical responses and perceptual outcomes being at least partially dissociable.

An unexpected finding was that the effects emerged primarily at the final assessment, 40 minutes after stimulation, unlike previous studies of brain-state-dependent rTMS reporting increased corticospinal excitability immediately after stimulation [5, 6, 48]. This discrepancy may reflect differences in stimulation protocol, outcome measures, or experimental context. Changes in thermal intensity perception are unlikely to result directly from increased corticospinal excitability, which primarily reflects the excitability of the motor corticospinal output pathway. Instead, behavioral effects may reflect the gradual propagation and consolidation of stimulation-induced plasticity across distributed sensorimotor and pain-modulatory networks. Although speculative, such network-level changes may develop more slowly than the corticospinal excitability changes captured by MEPs, potentially explaining the delayed perceptual effects and the strongest neurophysiological and behavioral effects at t40. More frequent post-stimulation measurements are needed to characterize their temporal evolution.

## Conclusion

In this proof-of-concept study, we provide initial evidence that mu-rhythm-dependent M1-rTMS delivered at the trough of the ongoing oscillation enhances corticospinal excitability and may modestly alter the perceived intensity of brief heat stimuli. These findings extend previous work on brain-state–dependent stimulation by suggesting oscillation-guided rTMS may have measurable perceptual correlates alongside its established neurophysiological effects. Notably, the observed increase in perceived intensity indicates that stimulation at this particular oscillatory phase may facilitate rather than attenuate pain-related processing. Further studies in larger cohorts are needed to establish the robustness and mechanisms of these perceptual effects and to determine whether stimulation delivered at different oscillatory phases could differentially influence nociceptive processing, potentially informing the development of individualized neuromodulatory approaches for chronic pain.

## Acknowledgment

During the preparation of this article, the authors used a Large Language Model (“ChatGPT”) to improve grammar and flow of the language. After using this tool, the authors reviewed and edited the content as needed and take full responsibility for the content of the publication.

## Funding

CL was supported by a FRIA doctoral grant and a SofinaBoël Fellowship by the Belgian Fund for Scientific Research (F.R.S.–FNRS), as well as by the Swiss National Science Foundation (P500-3_239275). GL was supported by the Fonds de la Recherche Scientifique (F.R.S.–FNRS) and by the Fondation Médicale Reine Elisabeth (F.M.R.E). PB was supported by Hub Life Science-Advanced Diagnosis (HLS-AD), PNRR PNC-E3-2022-23683266 PNC-HLS-DA, INNOVA-CUP: E63C22003780001», funded by the Italian Ministry of Health under the National Complementary Plan Innovative Health Ecosystem-Unique Investment Code: PNC-E.3.

## Author contributions (CRediT)

Conceptualization: CL, GL, PB; Methodology: CL, MN, AM, GL, PB; Software: CL, MN, PB; Validation: CL, PB; Formal analysis : CL; Investigation: CL, MN; Resources: PB; Data Curation: CL; Visualization: CL; Supervision: GL, PB; Project administration: CL, MN; Funding acquisition: CL, PB; Writing - Original Draft: CL; Writing - Review & Editing: CL, MN, AM, PB, GL

## Notes

### Competing Interest Statement

The authors have declared no competing interest.

