## Supplementary Materials for "Mu-rhythm-dependent rTMS of the motor cortex modulates thermal perception alongside corticospinal excitability"

Email: chiara.leu@tum.de

### 1. Primary analyses

#### 1.1. Group-level average waveforms of contact-heat evoked potentials

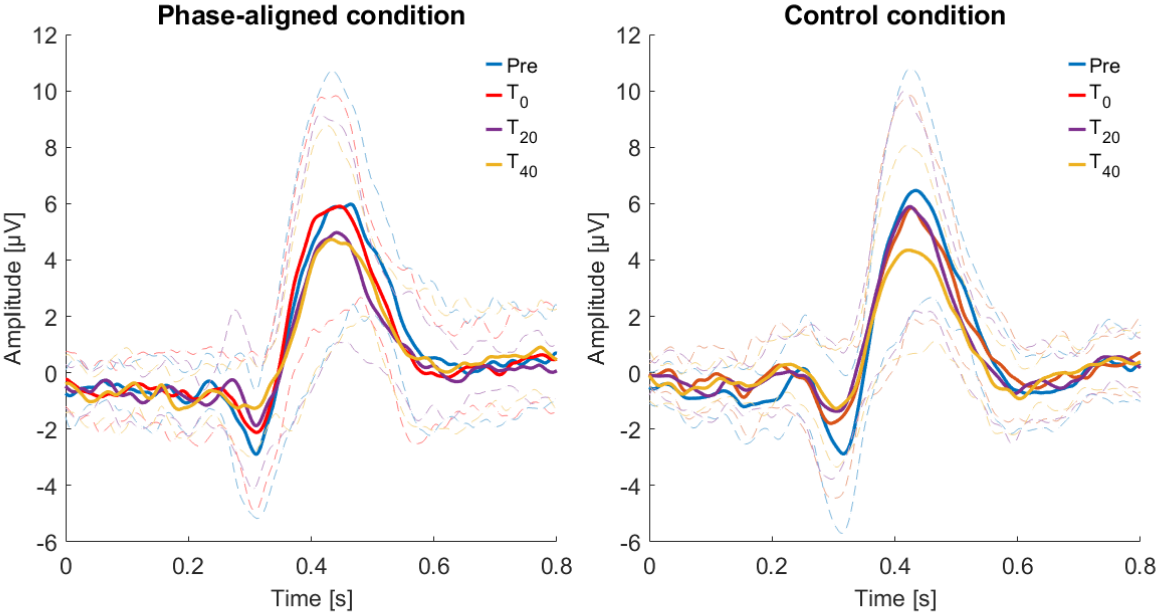


**Figure S.1. Group-level average waveforms of contact-heat evoked potentials.** Grand-average contact-heat evoked potential waveforms are shown for the pre-intervention assessment (Pre) and follow-up time points ($T_0$, $T_{20}$, and $T_{40}$) for the phase-aligned as well as the control condition. Solid lines represent the group-level mean amplitudes, while dotted lines indicate the corresponding standard deviations.

#### 1.2. Bayesian linear mixed models of primary variables of interest

| Factor | Level | MEP [uV] | CHEP [uV] | Perceived intensity [NRS] | Perceived pain [# painful stimuli] |
|---|---|---|---|---|---|
| Intercept<br>[95% HPD] | | 157.128<br>[87.369, 225.383] | 11.649<br>[8.604, 14.845] | 4.140<br>[2.748, 5.532] | 7.685<br>[1.350, 13.934] |
| Timepoint<br>[95% HPD] | $T_0$ | -25.155<br>[-85.939, 37.659] | -1.190<br>[-3.968, 1.565] | 0.162<br>[-0.546, 0.864] | 2.980<br>[-1.907, 7.841] |
| | $T_{20}$ | 3.888<br>[-58.025, 67.231] | -2.162<br>[-4.969, 0.698] | -0.073<br>[-0.768, 0.647] | 0.550<br>[-4.235, 5.369] |
| | $\mathbf{T_{40}}$ | 35.650<br>[-28.676, 99.261] | **-3.212**<br>**[-6.053, -0.484]** | 0.407<br>[-0.301, 1.126] | 2.152<br>[-2.664, 7.206] |
| Condition<br>[95% HPD] | Control | -0.389<br>[-62.630, 62.291] | -0.642<br>[-3.416, 2.203] | -0.069<br>[-0.784, 0.639] | 1.449<br>[-3.381, 6.299] |
| Timepoint x Condition<br>[95% HPD] | $T_0$ x Control | 1.097<br>[-88.998, 88.772] | 0.244<br>[-3.686, 4.185] | -0.086<br>[-1.082, 0.916] | -3.342<br>[-10.416, 3.614] |
| | $T_{20}$ x Control | -29.861<br>[-120.195, 60.598] | 0.700<br>[-3.215, 4.528] | -0.010<br>[-1.024, 0.996] | -0.579<br>[-7.532, 6.345] |
| | $\mathbf{T_{40}}$ **x Control** | **-92.942**<br>**[-182.980, -2.718]** | -0.382<br>[-4.299, 3.585] | -0.620<br>[-1.647, 0.361] | -3.171<br>[-10.078, 3.735] |
| Sigma<br>[95% HPD] | | 75.251<br>[64.171, 89.914] | 3.284<br>[2.794, 3.930] | 0.830<br>[0.709, 0.992] | 5.775<br>[4.924, 6.861] |
| Subject Intercept<br>[95% HPD] | | 90.133<br>[57.533, 150.396] | 3.818<br>[2.418, 6.558] | 2.161<br>[1.452, 3.600] | 8.915<br>[5.996, 14.637] |

**Table S.1. Output of the primary analysis using Bayesian linear mixed models.** Separate models (dependent variable ~ condition x timepoint + (1|subject) were fitted for motor-evoked potentials (MEPs), contact-heat evoked potentials (CHEPs) N2-P2 peak-to-peak amplitude, perceived intensity [NRS 0-10], perceived painfulness (binary assessment). HPD: highest posterior density, 95% HPD intervals represent the range containing 95% of the posterior distribution of the parameter. Bold estimates indicate population-level effects of interest for which the 95% HPD interval did not include zero.

##### 1.3. Planned posterior contrasts: phase-aligned – control condition

| | Timepoint | Estimate | 95% HPD (lower) | 95% HPD (upper) |
|---|---|---|---|---|
| **MEP** | Pre | 0.389 | -61.850 | 62.857 |
| | $T_0$ | -1.218 | -66.301 | 61.111 |
| | $T_{20}$ | 30.387 | -37.374 | 94.686 |
| | $\mathbf{T_{40}}$ | **93.306** | **32.046** | **158.097** |
| **CHEP** | Pre | 0.642 | -2.224 | 3.391 |
| | $T_0$ | 0.383 | -2.354 | 3.151 |
| | $T_{20}$ | -0.067 | -2.802 | 2.634 |
| | $T_{40}$ | 1.014 | -1.636 | 3.973 |
| **Perceived intensity** | Pre | 0.069 | -0.649 | 0.773 |
| | $T_0$ | 0.154 | -0.529 | 0.890 |
| | $T_{20}$ | 0.077 | -0.647 | 0.780 |
| | $\mathbf{T_{40}}$ | **0.688** | **0.006** | **1.414** |
| **Perceived painfulness** | Pre | -1.449 | -6.384 | 3.261 |
| | $T_0$ | 1.924 | -2.981 | 6.763 |
| | $T_{20}$ | -0.858 | -5.638 | 4.158 |
| | $T_{40}$ | 1.748 | -3.166 | 6.592 |

**Table S.1.1. Planned posterior contrasts between conditions at each timepoint.** Estimates represent the posterior median difference (phase-aligned – control), with 95% highest posterior density (HPD) intervals. Positive values indicate larger amplitudes / higher ratings in the phase-aligned condition. MEP: motor-evoked potentials, CHEPs: contact-heat evoked potentials N2-P2 amplitude. Bold estimates indicate contrasts for which the 95% HPD interval did not include zero.

#### 1.4. Planned posterior contrasts: post – pre rTMS

| Condition | Variable | Contrast | Estimate | 95% HPD (lower) | 95% HPD (upper) |
|---|---|---|---|---|---|
| Phase-aligned | MEP | $t_0$ - Pre | -25.155 | -83.566 | 39.317 |
| | | $t_{20}$ - Pre | 3.888 | -57.094 | 67.524 |
| | | $t_{40}$ - Pre | 35.650 | -30.728 | 96.258 |
| | CHEP | $t_0$ - Pre | -1.190 | -4.020 | 1.511 |
| | | $t_{20}$ - Pre | -2.162 | -5.020 | 0.616 |
| | | **$t_{40}$ - Pre** | **-3.212** | **-6.056** | **-0.490** |
| | Perceived intensity | $t_0$ - Pre | 0.162 | -0.548 | 0.861 |
| | | $t_{20}$ - Pre | -0.073 | -0.783 | 0.623 |
| | | $t_{40}$ - Pre | 0.407 | -0.308 | 1.115 |
| | Perceived pain | $t_0$ - Pre | 2.980 | -1.900 | 7.846 |
| | | $t_{20}$ - Pre | 0.550 | -4.333 | 5.243 |
| | | $t_{40}$ - Pre | 2.152 | -2.679 | 7.169 |
| Random | MEP | $t_0$ - Pre | -23.415 | -88.452 | 38.821 |
| | | $t_{20}$ - Pre | -25.775 | -91.837 | 37.933 |
| | | $t_{40}$ - Pre | -57.670 | -119.636 | 6.745 |
| | CHEP | $t_0$ - Pre | -0.946 | -3.711 | 1.743 |
| | | $t_{20}$ - Pre | -1.475 | -4.221 | 1.319 |
| | | **$t_{40}$ - Pre** | **-3.606** | **-6.414** | **-0.812** |
| | Perceived intensity | $t_0$ - Pre | 0.071 | -0.642 | 0.763 |
| | | $t_{20}$ - Pre | -0.082 | -0.814 | 0.602 |
| | | $t_{40}$ - Pre | -0.219 | -0.924 | 0.482 |
| | Perceived pain | $t_0$ - Pre | -0.371 | -5.271 | 4.432 |
| | | $t_{20}$ - Pre | -0.018 | -5.018 | 4.659 |
| | | $t_{40}$ - Pre | -0.989 | -6.002 | 3.657 |

**Table S.1.2. Planned posterior contrasts between timepoints for each condition.** Estimates represent the posterior median difference ($t_x$ - Pre), with 95% highest posterior density (HPD) intervals. Positive values indicate larger amplitudes / higher ratings in the phase-aligned condition. MEP: motor-evoked potentials, CHEPs: contact-heat evoked potentials N2-P2 amplitude. Bold estimates indicate contrasts for which the 95% HPD interval did not include zero.

### 2. Exploratory analyses

#### 2.1. CHEP N2 and P2 latency and amplitude

##### 2.1.1. Bayesian linear mixed models

| Factor | Level | N2 latency [ms] | P2 latency [ms] | N2 amplitude | P2 amplitude |
|---|---|---|---|---|---|
| Intercept<br>[95% HPD] | Intercept | 0.334<br>[0.308, 0.358] | 0.450<br>[0.422, 0.480] | -3.602<br>[-4.923, -2.207] | 7.695<br>[5.587, 9.832] |
| Timepoint<br>[95% HPD] | $T_0$ | -0.014<br>[-0.034, 0.006] | -0.010<br>[-0.032, 0.013] | 0.705<br>[-0.822, 2.186] | -0.368<br>[-1.995, 1.254] |
| | $T_{20}$ | -0.001<br>[-0.021, 0.019] | -0.003<br>[-0.026, 0.020] | 0.541<br>[-1.009, 2.050] | -1.355<br>[-2.979, 0.292] |
| | $T_{40}$ | -0.009<br>[-0.028, 0.011] | 0.003<br>[-0.020, 0.026] | **1.527**<br>**[0.040, 3.052]** | -1.582<br>[-3.229, 0.054] |
| Condition<br>[95% HPD] | Control | -0.008<br>[-0.028, 0.012] | -0.011<br>[-0.033, 0.012] | 0.071<br>[-1.428, 1.612] | -0.248<br>[-1.905, 1.415] |
| Timepoint x Condition<br>[95% HPD] | $T_0$ × Control | 0.010<br>[-0.018, 0.038] | 0.010<br>[-0.023, 0.041] | -0.450<br>[-2.615, 1.732] | -0.276<br>[-2.609, 2.029] |
| | $T_{20}$ × Control | -0.011<br>[-0.040, 0.017] | -0.014<br>[-0.047, 0.019] | 0.271<br>[-1.888, 2.445] | 0.680<br>[-1.637, 3.028] |
| | $T_{40}$ × Control | 0.005<br>[-0.023, 0.032] | 0.002<br>[-0.031, 0.034] | -0.288<br>[-2.451, 1.846] | -0.577<br>[-2.917, 1.734] |
| Sigma<br>[95% HPD] | | 0.023<br>[0.020, 0.028] | 0.027<br>[0.023, 0.032] | 1.794<br>[1.532, 2.148] | 1.919<br>[1.636, 2.308] |
| Subject Intercept<br>[95% HPD] | | 0.032<br>[0.020, 0.059] | 0.038<br>[0.024, 0.067] | 1.280<br>[0.690, 2.322] | 2.881<br>[1.883, 4.872] |

**Table S.2. Output of the primary analysis using Bayesian linear mixed models.** Separate models (dependent variable ~ condition x timepoint + (1|subject) were fitted for contact-heat evoked potentials (CHEPs) N2 and P2 amplitude and latency. HPD: highest posterior density, 95% HPD intervals represent the range containing 95% of the posterior distribution of the parameter. Bold estimates indicate population-level effects for which the 95% HPD interval did not include zero.

##### 2.1.2. Posterior contrasts between conditions: phase-aligned – control condition

| | Timepoint | Estimate | 95% HPD (lower) | 95% HPD (upper) |
|---|---|---|---|---|
| P2 latency | Pre | 0.011 | -0.011 | 0.034 |
| | $T_0$ | 0.002 | -0.021 | 0.024 |
| | $\mathbf{T_{20}}$ | **0.025** | **0.001** | **0.048** |
| | $T_{40}$ | 0.009 | -0.013 | 0.032 |
| N2 latency | Pre | 0.008 | -0.012 | 0.028 |
| | $T_0$ | -0.002 | -0.021 | 0.018 |
| | $T_{20}$ | 0.019 | -0.001 | 0.039 |
| | $T_{40}$ | 0.003 | -0.016 | 0.023 |
| N2 amplitude | Pre | -0.071 | -1.597 | 1.436 |
| | $T_0$ | 0.376 | -1.116 | 1.887 |
| | $T_{20}$ | -0.347 | -1.922 | 1.190 |
| | $T_{40}$ | 0.215 | -1.293 | 1.745 |
| P2 amplitude | Pre | 0.248 | -1.348 | 1.955 |
| | $T_0$ | 0.529 | -1.099 | 2.140 |
| | $T_{20}$ | -0.443 | -2.082 | 1.275 |
| | $T_{40}$ | 0.827 | -0.785 | 2.451 |

**Table S.2.1. Posterior contrasts between conditions.** Estimates represent the posterior median difference (Phase-aligned - Control), with 95% highest posterior density (HPD) intervals. Bold estimates indicate contrasts for which the 95% HPD interval did not include zero.

##### 2.1.3. Posterior contrast across timepoint: post – pre rTMS

| Condition | | Contrast | Estimate | 95% HPD (lower) | 95% HPD (upper) |
|---|---|---|---|---|---|
| Phase-aligned | P2 latency | $t_0$ - Pre | -0.010 | -0.032 | 0.013 |
| | | $t_{20}$ - Pre | -0.003 | -0.026 | 0.019 |
| | | $t_{40}$ - Pre | 0.003 | -0.020 | 0.025 |
| | N2 latency | $t_0$ - Pre | -0.014 | -0.034 | 0.006 |
| | | $t_{20}$ - Pre | -0.001 | -0.020 | 0.019 |
| | | $t_{40}$ - Pre | -0.009 | -0.028 | 0.012 |
| | N2 amplitude | $t_0$ - Pre | 0.705 | -0.834 | 2.169 |
| | | $t_{20}$ - Pre | 0.541 | -0.986 | 2.072 |
| | | **$t_{40}$ - Pre** | **1.527** | **0.021** | **3.025** |
| | P2 amplitude | $t_0$ - Pre | -0.368 | -2.042 | 1.191 |
| | | $t_{20}$ - Pre | -1.355 | -2.899 | 0.348 |
| | | $t_{40}$ - Pre | -1.582 | -3.234 | 0.043 |
| Random | P2 latency | $t_0$ - Pre | 0.000 | -0.023 | 0.023 |
| | | $t_{20}$ - Pre | -0.018 | -0.042 | 0.006 |
| | | $t_{40}$ - Pre | 0.005 | -0.019 | 0.026 |
| | N2 latency | $t_0$ - Pre | -0.004 | -0.024 | 0.015 |
| | | $t_{20}$ - Pre | -0.012 | -0.033 | 0.008 |
| | | $t_{40}$ - Pre | -0.004 | -0.023 | 0.017 |
| | N2 amplitude | $t_0$ - Pre | 0.254 | -1.246 | 1.765 |
| | | $t_{20}$ - Pre | 0.799 | -0.768 | 2.294 |
| | | $t_{40}$ - Pre | 1.242 | -0.313 | 2.702 |
| | P2 amplitude | $t_0$ - Pre | -0.653 | -2.291 | 0.981 |
| | | $t_{20}$ - Pre | -0.662 | -2.316 | 0.963 |
| | | **$t_{40}$ - Pre** | **-2.167** | **-3.747** | **-0.494** |

**Table S.2.2. Planned posterior contrasts across timepoints for each condition.** Estimates represent the posterior median difference ($t_x$ - Pre), with 95% highest posterior density (HPD) intervals. Bold estimates indicate contrasts for which the 95% HPD interval did not include zero.

#### 2.2. Resting-state EEG measures

##### 2.2.1. Bayesian linear mixed models

| Factor | Level | Aperiodic exponent | PAF | PAF power |
| --- | --- | --- | --- | --- |
| Intercept<br>[95% HPD] | | 0.591<br>[0.105, 1.057] | 10.378<br>[9.531, 11.254] | 0.051<br>[0.012, 0.090] |
| Timepoint<br>[95% HPD] | Post | 0.273<br>[-0.027, 0.572] | 0.145<br>[-0.567, 0.853] | **0.023**<br>**[0.002, 0.044]** |
| Condition<br>[95% HPD] | Control | 0.052<br>[-0.249, 0.351] | 0.200<br>[-0.521, 0.903] | 0.003<br>[-0.018, 0.024] |
| Timepoint x Condition<br>[95% HPD] | Post x Control | -0.255<br>[-0.681, 0.171] | 0.047<br>[-0.962, 1.093] | -0.017<br>[-0.048, 0.013] |
| Sigma<br>[95% HPD] | | 0.351<br>[0.275, 0.469] | 0.825<br>[0.647, 1.106] | 0.024<br>[0.019, 0.033] |
| Subject Intercept<br>[95% HPD] | | 0.666<br>[0.419, 1.178] | 1.108<br>[0.667, 1.937] | 0.056<br>[0.036, 0.101] |

**Table S.3. Output of the exploratory analysis of resting-state EEG measures using Bayesian linear mixed models.** Independent models of the shape (dependent variable ~ condition x timepoint + (1|subject) were used HPD: highest posterior density, 95% probability that the true parameters lie within these bounds. PAF: peak alpha frequency

##### 2.2.2. Posterior contrast between conditions: phase-aligned – control condition

| | Timepoint | Estimate | 95% HPD (lower) | 95% HPD (upper) |
|---|---|---|---|---|
| **Aperiodic exponent** | Pre | -0.052 | -0.356 | 0.241 |
| | Post | 0.204 | -0.109 | 0.520 |
| **PAF** | Pre | -0.200 | -0.912 | 0.510 |
| | Post | -0.250 | -0.967 | 0.476 |
| **PAF power** | Pre | -0.003 | -0.024 | 0.018 |
| | Post | 0.014 | -0.008 | 0.036 |

**Table S.3.1. Posterior contrasts between conditions at each timepoint.** Estimates represent the posterior median difference (phase-aligned – control), with 95% highest posterior density (HPD) intervals. PAF: peak alpha frequency.

##### 2.2.3. Posterior contrast across timepoints: post – pre rTMS

| | Condition | Contrast | Estimate | 95% HPD (lower) | 95% HPD (upper) |
|---|---|---|---|---|---|
| **Aperiodic exponent** | Phase-aligned | Post-Pre | 0.273 | -0.028 | 0.569 |
| | Control | Post-Pre | 0.018 | -0.306 | 0.310 |
| **PAF** | Phase-aligned | Post-Pre | 0.145 | -0.572 | 0.846 |
| | Control | Post-Pre | 0.194 | -0.556 | 0.896 |
| **PAF power** | **Phase-aligned** | **Post-Pre** | **0.023** | **0.002** | **0.043** |
| | Control | Post-Pre | 0.006 | -0.017 | 0.027 |

**Table S.3.2. Posterior contrasts across timepoints for each condition.** Estimates represent the posterior median difference (Post - Pre), with 95% highest posterior density (HPD) intervals. PAF: peak alpha frequency. Bold estimates indicate contrasts for which the 95% HPD interval did not include zero.
